# Socioeconomic structure organizes source–sink dynamics of SARS-CoV-2 transmission across an urban landscape

**DOI:** 10.64898/2026.12.03.771284

**Authors:** Juan Bolanos, Alex Dornburg, Jessica Roseberry, Cynthia Gibas

## Abstract

Human mobility strongly structures the spread of respiratory viruses through urban environments, and socioeconomic conditions shape the occupational, residential, and transportation networks through which those movements occur. These processes generate persistent differences in disease burden and connectivity among neighboring populations. However, whether socioeconomic organization also structures the source-sink dynamics of viral lineage transmission within cities remains poorly understood. We analyzed 2,506 SARS-CoV-2 genomes collected across Mecklenburg County, North Carolina, between May 2021 and May 2022, and combined phylogenetic approaches to estimate viral transmission across socioeconomically differentiated regions of the Charlotte metropolitan area. Our results reveal extensive geographic exchange of SARS-CoV-2 lineages, with strongly directional lineage movement in which the lower-income Arc neighborhoods emerged as the dominant source of dispersal across the metropolitan network. We reveal a marked difference between regions in their export propensity, with the Arc exhibiting substantially greater outward lineage dispersal. Major transportation corridors facilitated connectivity, without emerging as dominant sources of onward dispersal. Finally, we demonstrate how emergent source–sink roles depended on spatial scale, as populations with limited metropolitan-wide export became detectable sources for the smaller insular populations embedded within the metropolitan network. Together, these results demonstrate that disease burden and dispersal potential represent distinct dimensions of an urban epidemic and that the epidemiological role of a population depends on its position within a socioeconomically structured transmission network. More broadly, our findings suggest that urban socioeconomic organization can shape not only where infections accumulate, but also the dominant pathways through which respiratory viruses move across cities.

**Author Summary:** Respiratory viruses move through cities as people travel between homes, workplaces, schools, and other parts of their daily lives. These movements are shaped by the social and economic structure of a city, and neighborhoods can differ substantially in transportation access, employment patterns, and exposure to infection. However, we know much less about whether these differences cause some parts of a city to consistently send viral lineages into others. We analyzed 2,506 SARS-CoV-2 genomes collected across Mecklenburg County, North Carolina, and used their evolutionary relationships to reconstruct how viral lineages moved through the Charlotte metropolitan area. Viral movement was highly directional. The lower-income Arc region was the dominant source of viral lineages moving into other parts of the county, whereas other regions contributed substantially less to citywide spread. We also found that these roles depended on scale. Some populations that were weak sources across the city became important sources for smaller populations such as the UNC Charlotte campus, and major transportation corridors connected regions without themselves becoming dominant sources. These findings show that where infections accumulate and where viral lineages originate are not necessarily the same. Understanding how the social and economic geography of individual cities shapes these directional pathways may therefore provide a more complete picture of how respiratory viruses spread through urban populations.

## Introduction

Complex interactions between population density, social structure, and human mobility shape epidemic dynamics of respiratory viruses in urban environments [1,2]. Over the past decade, numerous studies have shown that geographic proximity alone often does not adequately predict spatial transmission dynamics, as the degree of connectivity between populations can be more predictive of pathogen spread [3–5] than physical distance[6]. This distinction between geographic distance and network connectivity has long been central to biogeography, where dispersal across landscapes is structured by the pathways linking populations [7–9]. However, connectivity does not necessarily capture the directionality of movement across linked populations. This distinction is of particular importance in urban landscapes, as daily mobility can be strongly asymmetric. Some neighborhoods consistently export more commuters to connected regions than they receive, generating asymmetric flows across socially segregated regions through work, education, or service-related travel [10–12]. As respiratory viral lineages often exhibit directional asymmetries in transmission linked to human mobility patterns [13,14], this raises the question of whether socially segregated mobility patterns give rise to spatially clustered sources of viral spread through urban landscapes.

Urban mobility patterns are often organized through socioeconomic stratification which shapes where people live, work, study, or access services, that in turn yield persistent differences in the direction and intensity of movement among neighborhoods [15,16]. The epidemiological consequences of this structure may be profound. Mobility patterns directly impact viral transmission pathways [13,14] and neighborhood-level socioeconomic conditions have been associated with influenza transmission and disease burden for over a century [17,18]. In urban settings where asymmetric mobility is consistently aligned with socioeconomic structure, socially differentiated regions could therefore occupy unequal roles in the dispersal of respiratory viruses. In such a scenario, biogeographic theory predicts that persistent differences in directional movement would result in some populations disproportionately contributing to outward dispersal while others disproportionately receive incoming dispersers [19]. The effect of directional movement on incidence patterns emerged clearly during the early COVID-19 pandemic, where asymmetric travel fluxes from major population centers shaped the spatial distribution of cases [20]. Likewise, across regional and urban systems, commuting patterns [21], highway connectivity [22], and movement among population centers [23] have all emerged as important predictors of SARS-CoV-2 spread. However, these epidemiological patterns provide little insight into the degree to which the socioeconomic directional structure of urban mobility reflect spatial viral transmission pathways.

Recent advances in phylogeographic methods now permit the reconstruction of the spatial pathways of viral transmission [24–26]. Meanwhile, genomic epidemiology programs have generated the high resolution data required to test whether those movements correspond to socioeconomic patterns of connectivity [27–29] or closed institutional settings [30–32]. However, such efforts have often been limited by spatiotemporal sampling bias and limited socioeconomic data [33–36]. Several recent studies have suggested that asymmetric source-sink dynamics may be a recurrent feature of viral spread across spatial scales. For example, densely populated urban centers in Texas were found to disproportionately export infections into rural regions [37]. At the opposite spatial scale, SARS-CoV-2 infections among university students were similarly asymmetric, with off-campus populations repeatedly seeding infection clusters in dormitories and little movement occurring in the reverse direction [32]. These findings suggest that persistently unequal roles in viral dispersal networks at both regional and highly localized scales may not be uncommon. Access to a large collection of COVID-19 isolate sequences resolved geospatially to zip-code level allows us to ask whether comparable source–sink dynamics structure viral movement among well-characterized socioeconomically differentiated populations within a single urban landscape.

The city of Charlotte (Mecklenburg County, North Carolina) provides a particularly well-suited urban system for testing whether socioeconomic structure is reflected in viral transmission pathways. The city is characterized by a well-documented socioeconomic divide between two broad population corridors, the Arc and the Wedge, that differ in income, racial composition, transportation access, and commuting behaviors [38]. The Arc comprises a lower-income crescent-shaped zone extending around the north, east, and west of Uptown Charlotte, whereas the Wedge comprises predominately higher-income neighborhoods concentrated south of Uptown and stretching toward the South Carolina border. [39]. The Arc encompasses nearly half of the population of Mecklenburg County and includes many of the city’s lower-income communities and areas that have faced historical underinvestment, with an average household income approximately $12,600 below the citywide average. In contrast, average household incomes in major Wedge districts such as South End or Ballantyne approach or exceed $100,000. However, the Arc and Wedge are not socially or spatially isolated populations. Instead, they are linked by repeated and directionally uneven flows of workers, students, and service-sector employees [38]. This pattern reflects the spatial separation of residence and employment across the city, with many lower-income residents concentrated in the Arc while major employment, commercial, and service centers are disproportionately located within or adjacent to the Wedge. Socioeconomic differences in transportation access further structure these movements. Approximately 13,000 households in the Arc lack access to a personal vehicle and rely more heavily on public transit, walking, and carpooling, whereas residents of the Wedge are substantially more likely to commute by private automobile. These contrasts in movement and transportation were also reflected in the spatial distribution of COVID-19 incidence, with dramatically higher per-capita infection rates concentrated in Arc versus Wedge neighborhoods [40]. This convergence of socioeconomic stratification, asymmetric mobility, and unequal disease incidence raises the possibility that the socioeconomic organization is not merely associated with where infections accumulate, but also shapes how viral lineages move through this built environment.

Here we integrate extensive SARS-CoV-2 genomic data (n = 2,506) from viral genomes sampled across Mecklenburg County with a time-calibrated phylogenetic framework to test whether the socioeconomic organization of Charlotte is reflected in the direction and structure of viral transmission pathways. Using samples collected between May 2021 and May 2022, we combine time-calibrated phylogenies [41][42] and ancestral state reconstructions [43][42] within a Bayesian phylodynamic framework [44] to quantify lineage movement within the metropolitan landscape. By assessing which regions in this network primarily export or receive viral lineages, we evaluate the degree to which populations assume asymmetric source-like and sink-like roles in viral transmission pathways, including assessment of whether viral dispersal is disproportionately associated with the Arc. We further evaluate whether additional source and sink populations emerge within the broader metropolitan network and whether major transportation features facilitate viral movement across otherwise differentiated regions. Collectively, our analyses provide new insights into how the socioeconomic organization of a metropolitan system can impose persistent directionality on pathogen dispersal, with implications for identifying populations and mobility pathways that structure pathogen dispersal. Our findings offer public health authorities an empirical basis for understanding the spatiotemporal dynamics of transmission within the urban landscape.

## Results & Discussion

### Socioeconomic stratification of Mecklenburg County corresponds with disease burden

To characterize the socioeconomic landscape of Mecklenburg County across which SARS-CoV-2 circulated, we aggregated publicly available demographic and economic data partitioned into the Arc, Wedge and Upper regions as defined by the Charlotte Future 2040 Comprehensive Plan and the city’s Built City Equity Atlas (**Figure 1A**). Only 32.7 % of Arc residents identify as white, compared with 43% city-wide. The Wedge and Upper contain substantially higher concentrations of predominately White neighborhoods (**Figure 1B**). Income levels mirrored the demographics of these partitions, with the Arc also containing many of the county’s lowest-income neighborhoods (**Figure 1C**). Consistent with socioeconomic disparities in incidence reported during the early phases of the pandemic in other U.S. cities [45–47], COVID-19 incidence was also disproportionately concentrated with the Arc (**Figure 1D**). Our genomic sampling closely tracked the spatial distribution of countywide incidence across 32 ZIP codes, with sampling intensity positively associated with incidence after accounting for spatial covariance (GLS slope = 20 cases per 100,000 per additional sampled sequence, *p* = 0.002; Spearman’s ρ = 0.42, *p* = 0.017; **Figure 1E**). Some residual spatial structure remained in this relationship (Moran’s *I* = 0.22, *p* = 0.018; exponential spatial range = 8.5 km), indicating that sampling intensity did not fully capture local geographic variation in incidence. Incidence was also negatively associated with median household income across ZIP codes, with approximately 653 fewer cases per 100,000 residents for each $10,000 increase in median income (GLS slope = −653, *p* = 0.004; Spearman’s ρ = −0.53, *p* = 0.003; **Figure 1F**). In contrast to the sampling-incidence relationship, residuals from the income model showed no detectable spatial autocorrelation (Moran’s *I* = 0.08, *p* = 0.498; exponential spatial range = 4.7 km), indicating that the income-incidence association was not explained simply by spatial clustering among neighboring ZIP codes. During this time period, public health officials also reported strong spatial structuring in uptake of the initial 2021 vaccination rollout between neighborhoods in the Arc relative to Wedge and Upper Charlotte, with uptake levels often below 30% in the former as compared to 70-90% in the latter [48]. However, differences in vaccination coverage alone are unlikely to explain the persistence of this incidence pattern.

**Figure 1.**
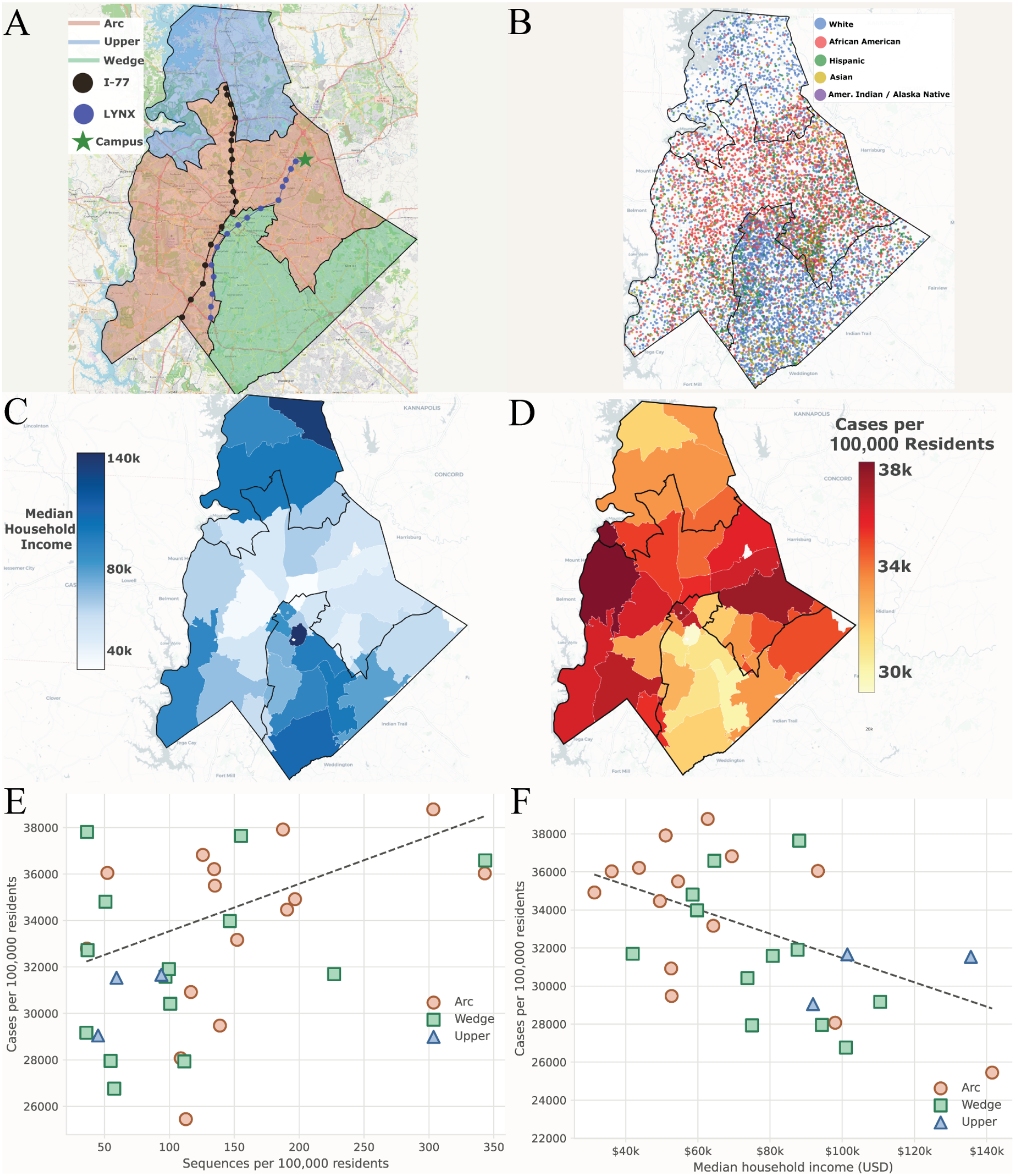
Socioeconomic and SARS-CoV-2 incidence patterns across Mecklenburg County, North Carolina. **(A)** Geographic delineation of the study area showing the Arc, Wedge, and Upper socioeconomic regions used throughout the analyses, together with the I-77 highway corridor, LYNX light-rail corridor, and University of North Carolina at Charlotte campus. Regional boundaries follow the spatial framework defined by the Charlotte Future 2040 Comprehensive Plan and Built City Equity Atlas projected onto the Mecklenburg County map [65]. **(B)** Spatial demographic structure associated with the Arc, Wedge, and Upper regions. Points indicate residents classified as White, African American, Hispanic, Asian, or American Indian/Alaska Native. Dot positions indicate aggregate composition within each geographic unit and do not correspond to actual residential locations. **(C)** Median household income across ZIP codes within the study area from high (dark shading) to low (light shading) median income. **(D)** Cumulative SARS-CoV-2 incidence during the study period, expressed as reported cases per 100,000 residents by ZIP code. **(E)** Relationship between SARS-CoV-2 incidence and genomic sampling intensity across 32 ZIP codes represented outside the university campus. **(F)** Relationship between SARS-CoV-2 incidence and median household income across 29 ZIP codes represented outside the university campus. Dashed lines in **E–F** indicate fitted relationships, points are colored and shaped by socioeconomic region. Basemap tiles CARTO (CC BY 3.0) and the OpenStreetMap standard tile layer; map data OpenStreetMap contributors (ODbL).

The primary vaccination campaign for the general population in Charlotte began in the Spring of 2021 [49], such that vaccinated individuals entered the study period with high circulating anti-S and neutralizing antibody titers that are strongly associated with protection from infection against early circulating SARS-CoV-2 lineages [50–53]. However, shortly after this campaign, the emergence of the Delta and subsequent Omicron variants substantially reduced the effectiveness of serum based antibodies to protect against infection [54–56]. Delta was approximately eightfold less sensitive than early circulating strains to vaccine-elicited serum neutralization [57], while Omicron was even more evasive [58]. For example, sera collected within weeks of second-dose vaccination by either BNT162b2 or ChAdOx1 demonstrated stark reductions in neutralization against Omicron [59], and little to no neutralization activity five months after vaccination [54]. Clinical and longitudinal studies have subsequently underscored the epidemiological consequences of this immune escape. Prior vaccination generally provided an incomplete barrier to infection and onward transmission and instead remained as an important determinant of disease severity [55,60–62]. Subsequent efforts to increase protection through booster vaccination in this region were not met with high levels of uptake [63], with the uptake of the Omicron specific booster reported to be as low as 3% of the population in Mecklenburg County [64]. Vaccination status is therefore unlikely to account for the persistent disparity in incidence levels observed between Charlotte area regions during this time period, and these data instead suggest that factors such as chronic heterogeneity in exposure and opportunities for transmission to be important determinants of spatial incidence trends.

### Viral lineage movement reveals an Arc-centered source-sink network

Maximum likelihood based phylogenetic analyses of more than 2,000 viral genomes sequenced sampled across the greater Charlotte metropolitan region revealed a history of extensive transmission between geographic regions (**Figure 2A**). Subclades consistently contained viral lineages sampled from the Arc, Wedge, Upper, Campus, LYNX, and I-77 regions, indicating repeated geographic exchange among populations and little evidence for prolonged spatial isolation during the study period. These patterns are consistent with the rapid mixing expected during sustained transmission across a highly connected urban landscape [66]. However, our analyses of the directionality of lineage movement revealed strong support for a highly asymmetric viral dispersal network. Bayesian ancestral state reconstruction identified the Arc as the dominant source of viral dispersal across the metropolitan network, with strongly supported transitions from the Arc into every other defined region (**Figure 2B–C**). In contrast, reciprocal movement back into the Arc was consistently weaker (**Figure 3A**), reflecting estimated transmission rates from the Arc to other regions that were in many cases several orders of magnitude higher than transmissions in the reverse direction (**Figure 3B**). Collectively, these results identify the Arc as the dominant source of SARS-CoV-2 lineage dispersal across the metropolitan network.

**Figure 2.**
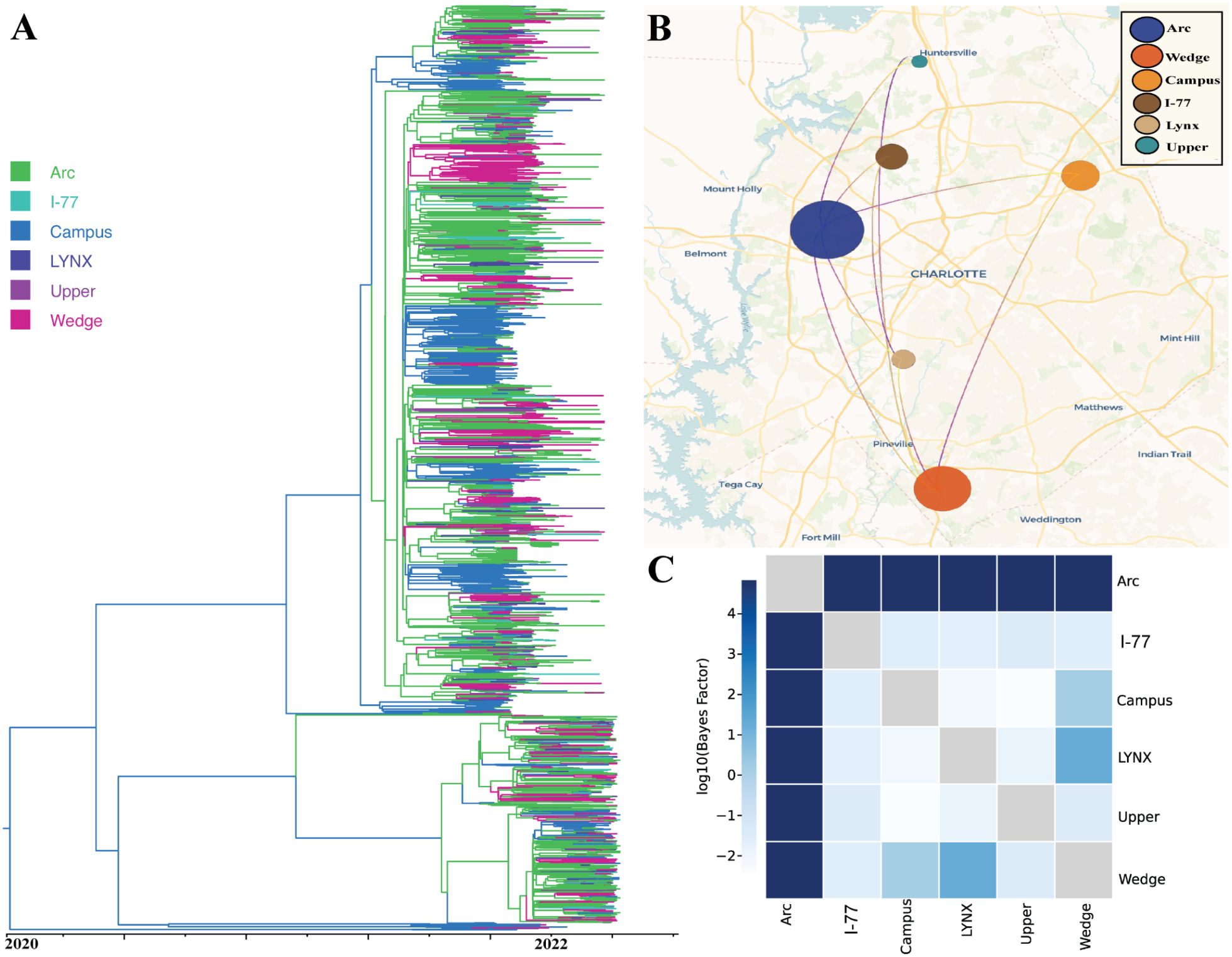
Phylogenetic structure and directional dispersal of SARS-CoV-2 across regions of Mecklenburg County, North Carolina. **(A)** Time calibrated maximum-likelihood phylogeny of 2,506 SARS-CoV-2 genomes, with terminal branches colored according to sampling region: Arc (green), I-77 corridor (teal), Campus (light blue), LYNX light rail corridor (dark blue), Upper (purple), and Wedge (magenta). The x-axis indicates time. **(B)** Geographic representation of viral lineage movement inferred from Bayesian ancestral-state estimation. Circles denote the six geographic states used in the analysis, with circle size proportional to the inferred volume of lineage exports originating from each region. Curved links indicate supported directional transitions among regions, with line width proportional to the inferred magnitude of lineage movement **(Supplemental Table 1)**. Circles are positioned at a representative coordinate within its corresponding region. **(C)** Bayes factor support for pairwise directional transitions among geographic states. Rows indicate the inferred origin and columns the inferred destination of each transition. Cell shading represents log10 Bayes factor support for a non-zero transition rate, with darker shading indicating stronger statistical support; Grey diagonal cells represent within-state comparisons.

**Figure 3.**
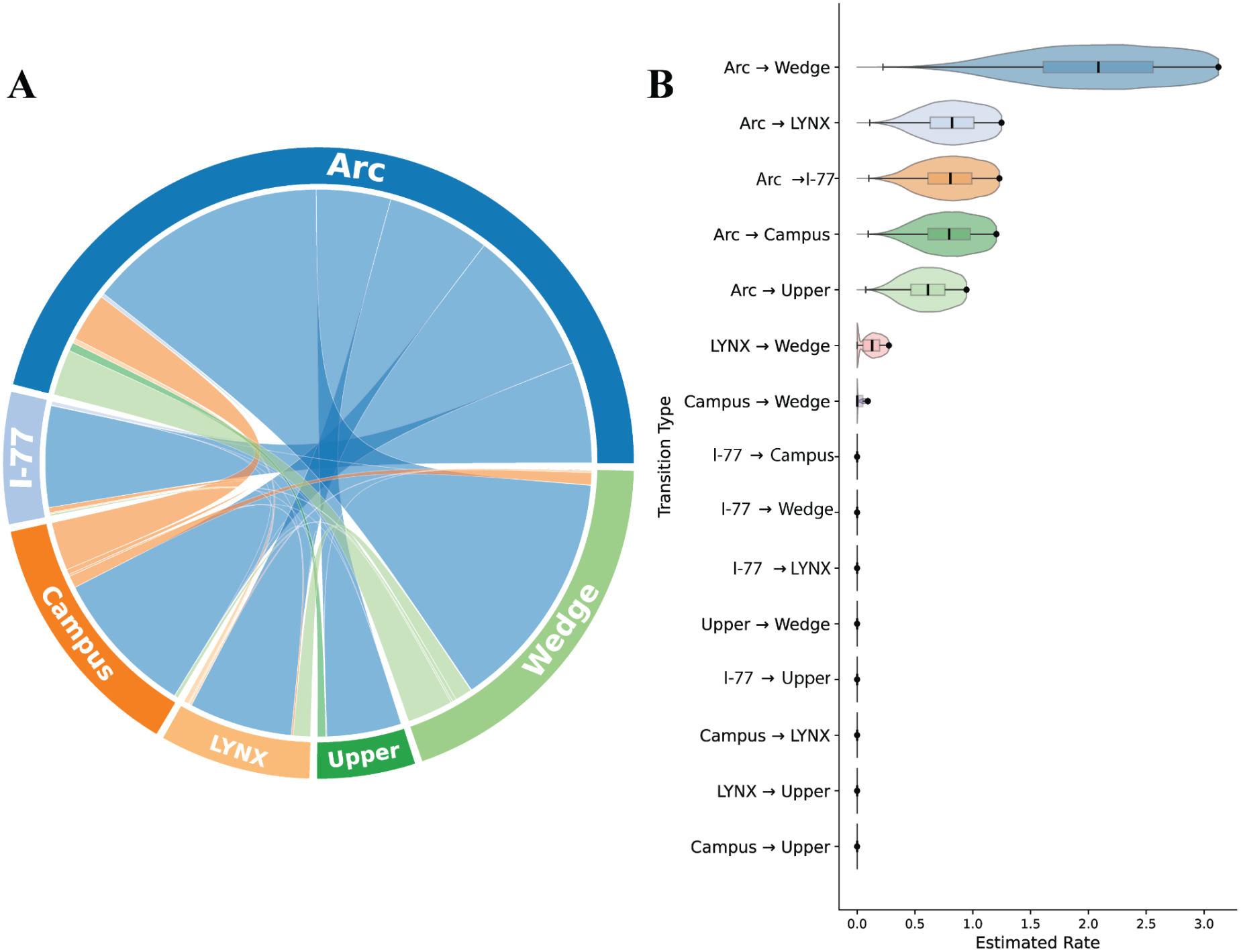
Magnitude and directionality of SARS-CoV-2 lineage movement among regions of Mecklenburg County. **(A)** Chord diagram summarizing inferred ancestral-state transitions among the Arc, Wedge, Upper, Campus, LYNX light-rail corridor, and I-77 highway corridor from the maximum clade credibility tree (Figure 2). Ribbon width is proportional to the number of inferred lineage transitions between regions, and ribbon color denotes the inferred source region. Self-transitions are excluded. **(B)** Posterior distributions of estimated directional transition rates among region pairs from the Bayesian discrete ancestral-state reconstruction. Each violin represents the posterior distribution for a supported directional transition, with the central box indicating the interquartile range and the internal line indicating the median estimate. Transition pairs are ordered by estimated rate, with Arc-to-Wedge exhibiting the highest posterior rate, followed by Arc-to-LYNX, Arc-to-I-77, Arc-to-Campus, and Arc-to-Upper.

Transmission asymmetry between geographic areas emerged as a recurrent feature in studies of SARS-CoV-2 infection histories, with genomic analyses repeatedly identifying individual cities or counties that disproportionately exported viral lineages into surrounding populations [37,67–69]. Efforts to disrupt these connections consequently became a major component of pandemic mitigation, with restrictions on travel, workplaces, education, and other forms of population movement repeatedly deployed to reduce opportunities for transmission [70–72]. However, the capacity to reduce mobility in response to these interventions was itself strongly structured by socioeconomic conditions [14,73,74]. Across the United States, residents of lower-income neighborhoods reduced their mobility less than residents of wealthier neighborhoods often due to reduced opportunities for remote employment and continued dependence on essential travel [75–77]. A growing body of work has linked socioeconomic differences in mobility, occupation, and contact with heightened risk of disease from SARS-CoV-2 or other highly transmissible respiratory viruses [14,78]. Our results build on this work by demonstrating how highly stratified socioeconomic differences in movement can manifest as persistent directional viral transmission shaping the directional dispersal even among closely adjoining neighborhoods. More broadly, this suggests that socioeconomic stratification may shape not only the magnitude of disease burden across a city, but also the epidemiological role that individual neighborhoods occupy within the larger transmission network.

### Regional export propensity reveals spatial variation in source-sink dynamics

Persistent directionality in lineage movement creates an uneven epidemiological landscape in which connected populations can occupy fundamentally different positions within the same transmission network. However, patterns of local incidence alone can not distinguish between populations that repeatedly generate outward dispersal versus those whose burden is sustained largely by introductions from elsewhere [79,80]. In Charlotte, our findings identify both types of populations and suggest that their epidemiological roles can depend on the spatial scale at which transmission is considered. At the metropolitan scale, the Arc exhibited the highest propensity to export viral lineages, with pairwise posterior comparisons providing strong support for greater export propensity than every other region **(Figure 4A)**. In contrast, all other regions exhibited export propensities approximately three- to fourfold lower than the Arc. Among these, the Wedge and Upper regions showed comparable export propensities that were broadly similar to that of the LYNX transit corridor. Viral lineage movement out of these regions was disproportionately directed towards the UNC Charlotte campus, with pairwise comparisons between these source populations and the campus yielding positive log-odds ratios whose confidence intervals excluded zero (**Figure 4B**). Estimated export propensities further indicated that lineages entering the Campus were unlikely to contribute substantially to onward metropolitan dispersal (**Figure 4A**), consistent with previous work identifying the on-campus population as a transmission sink repeatedly seeded from outside the university community [32]. This result demonstrates how populations that appear predominantly sink-like at the metropolitan scale can nevertheless become important sources for smaller populations nested within the same network, thereby highlighting that source–sink roles are relational rather than fixed properties of geographic regions.

**Figure 4.**
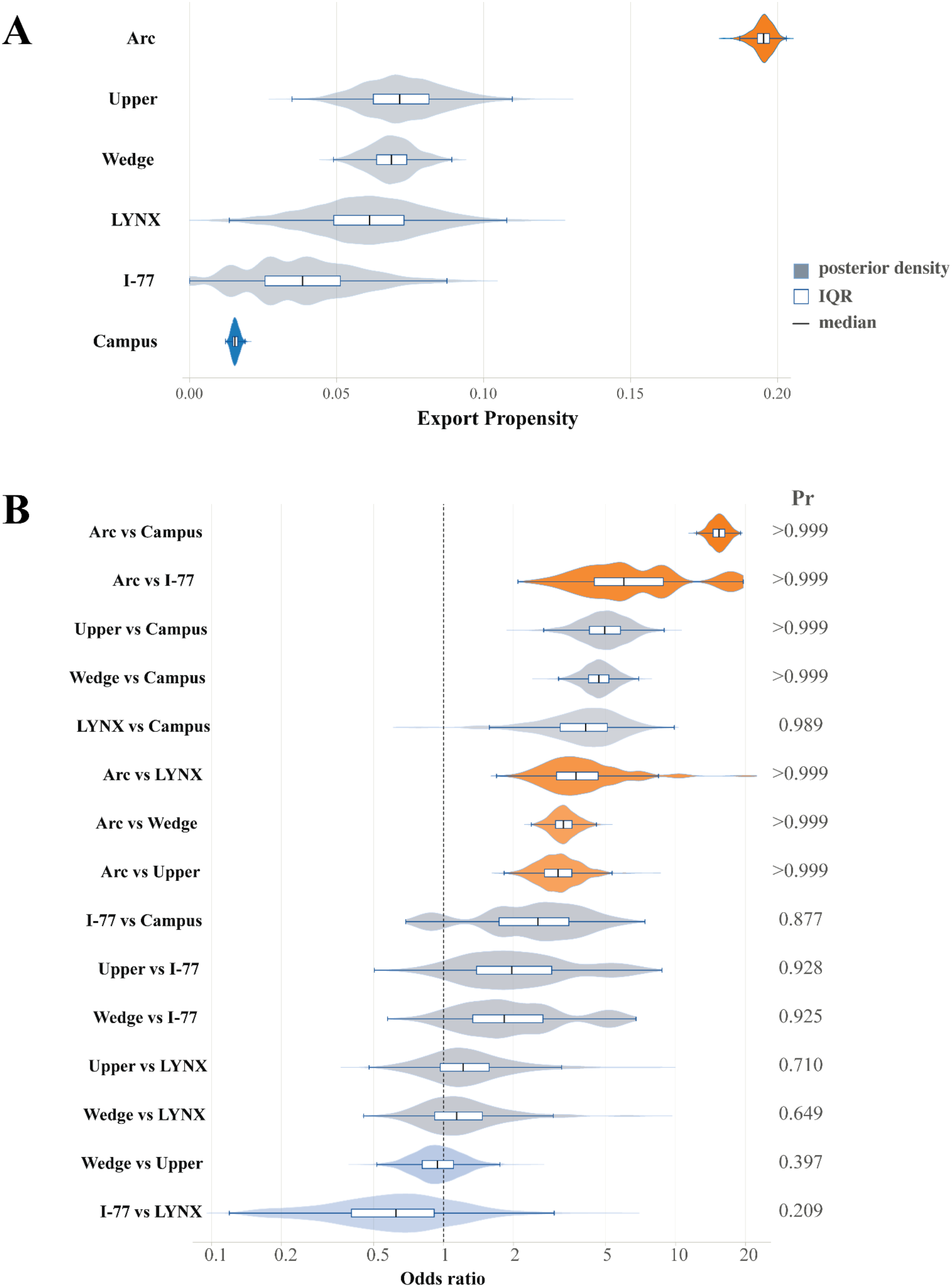
Regional variation in SARS-CoV-2 lineage export propensity across the Charlotte metropolitan network. **(A)** Posterior distributions of lineage export propensity for the Arc, Upper, Wedge, LYNX light-rail corridor, I-77 highway corridor, and Campus. Export propensity is defined as the proportion of reconstructed dispersal events originating within a state that transition to a different state rather than remaining within the source population. States are ordered by posterior median export propensity. **(B)** Pairwise odds ratios comparing export propensity between states. Values greater than 1 indicate greater export propensity for the first state listed in each comparison, whereas values below 1 indicate greater export propensity for the second. The dashed vertical line denotes equal export odds (odds ratio = 1), and the x-axis is shown on a logarithmic scale. *Pr* denotes the posterior probability that the odds ratio exceeds 1, calculated as the proportion of posterior trees supporting greater export propensity for the first state in each comparison. In both panels, shaded violins show posterior density, white boxes denote interquartile ranges, black lines indicate posterior medians, and horizontal whiskers represent 95% highest posterior density intervals. Estimates were calculated from 3,000 post-burn-in posterior trees pooled across four independent MCMC chains and therefore incorporate uncertainty in phylogenetic reconstruction and ancestral-state assignment rather than variation among directly observed transmission events. Numerical estimates are provided in **Supplemental Tables 2 & 3**.

Epidemiological source-sink dynamics are shaped by transportation networks that can impose strong spatial structure on respiratory-virus transmission by repeatedly connecting otherwise differentiated populations [14,81–83]. However, movement along a transportation corridor does not necessarily imply that populations distributed along that corridor become important sources of onward transmission. In Charlotte, neither of the two major transportation corridors approached the Arc in export propensity, with the I-77 region in particular showing very little evidence of disproportionate lineage export (**Figure 4A**). This likely reflects commuters using personal vehicles to traverse this highway corridor, thereby limiting transmission to occur primarily in the residential, occupational, or social environments connecting their journeys. Individuals residing in the Lynx corridor similarly exhibited low levels of viral lineage export that were generally similar to those exhibited by residents of the Upper and Wedge areas. In both cases, there was a strong signal of viral export from Arc-derived lineages into populations located along these transportation corridors, rather than a signal of consistent high export (**Figure 4B**). These results are consistent with work demonstrating that proximity to transportation corridors may not be predictive of incidence risks in urban settings [84]. Instead, transmission risk is often concentrated in the contact environments created at origins and destinations [75,85]. This underscores the increased recognition that major transportation infrastructure may structure the pathways available for pathogen dispersal [82,86–88] without itself defining the populations that sustain onward transmission.

Collectively, our analyses reveal a hierarchical urban transmission network in which source, sink, and intermediary roles depend on both spatial scale and the population being considered. At the metropolitan scale, the Arc dominates outward lineage dispersal, while at finer scales the Wedge and Upper become detectable sources for the Campus, a population that remains predominantly sink-like within the larger network. Transportation-corridors provide yet another role, facilitating connectivity without necessarily generating substantial onward export for the populations that reside near them. These distinctions highlight how evolutionary analyses can provide additional information about the urban disease landscape that cannot be discerned from incidence or mobility data alone, as populations with similar case burdens or connectivity may occupy very different positions within the transmission network. For example, the role of the university as a regional transmission sink suggests that continued resolution of urban transmission pathways at different spatial scales could help to identify strategically positioned convergence points, including commuter institutions such as universities, that serve as sentinels for transmission across the urban landscape. Fine-scale genomic surveillance may therefore be especially valuable for identifying these otherwise cryptic spatial epidemiological patterns that can enhance the efficacy of public health guidance or other mitigation strategies at varying spatial scales of transmission.

## Conclusion

Urban respiratory-virus transmission is often described in terms of where infections accumulate. Such a focus is certainly of incredible value for understanding the spatial accumulation of disease burden [89–91]. However, accumulation alone does not reveal how populations function within the transmission network. Across the Charlotte metropolitan region, we show that SARS-CoV-2 lineage movement was strongly directional, with the Arc repeatedly occupying the dominant source position despite extensive phylogenetic interspersion among regions. Major transportation corridors likely facilitated connectivity without adjacent populations emerging as dominant sources of onward dispersal themselves. The role of populations shaping directional transmission was modulated by spatial scale of investigation, with Wedge and Upper populations that contributed relatively little to metropolitan-wide export becoming detectable sources for smaller recipient populations such as the UNC Charlotte campus. Together, these results demonstrate that disease burden and dispersal potential represent distinct dimensions of an urban epidemic, and that the epidemiological role of a population emerges from its position within a socioeconomically structured, scale-dependent transmission network. Socioeconomics therefore shape not only where infections accumulate, but also the movement of viral lineages across the urban landscape.

It is clear that human mobility structures the spread of influenza[92,93], SARS-CoV-2 [67,94], and other respiratory viruses [95–97], and that socioeconomic conditions influence the occupational, residential, and transportation networks through which those movements occur [10,11,73]. However, the extent to which different forms of urban socioeconomic organization produce distinct and repeatable source–sink architectures across pathogens, epidemic periods, and mitigation regimes remains largely unresolved. Charlotte represents only one such configuration, with its pronounced Arc–Wedge structure and commuting patterns, and there is little reason to expect the same directional pattern to emerge in cities organized around different histories of employment, transportation, or residential development. Comparative genomic surveillance across contrasting urban systems will therefore be necessary to determine which features of source–sink structure are broadly shared and which arise from the particular social and spatial organization of individual cities. Such work could shift the study of urban epidemics from mapping where disease burden accumulates toward identifying how different urban landscapes channel pathogen dispersal. Evolutionary and phylogeographic approaches are particularly powerful in this context as they recover the history of transmission from past outbreaks and can facilitate comparisons across pathogens, epidemic periods, and changes in human behavior. Mapping those histories onto the social and economic geography of individual cities may therefore provide critical historical insights that reveal distinct epidemiological networks that can, in turn, inform where public health policy and guidance are most likely to mitigate viral transmission.

## Materials and Methods

### Sample Collection and RNA extraction

We analyzed 2,506 high-quality SARS-CoV-2 genomes collected across Mecklenburg County between May 1, 2021 and May 31, 2022, including 947 student-associated cases and 1,559 non-student-associated cases. This interval spans circulation of the Delta variant and the emergence and subsequent expansion of Omicron. The sampling window was selected to align with the operational period of the North Carolina Coronavirus Variant Sequencing (CORVASEQ) surveillance network, a statewide genomic surveillance partnership between the North Carolina Department of Health and Human Services and the North Carolina Policy Collaboratory established to coordinate representative SARS-CoV-2 sequencing across all 100 counties in North Carolina [98]. Restricting the analysis to this interval provided more uniform sequencing coverage across the Charlotte metropolitan area and reduced heterogeneity associated with earlier, pre-CORVASEQ sampling.

Student-associated samples were collected through the University of North Carolina at Charlotte COVID Testing Center, which was subsequently incorporated into the Student Health Center, whereas non-student-associated samples were collected through StarMed, a network of community testing clinics contracted by Mecklenburg County. Viral RNA was extracted independently at each facility. StarMed used the KingFisher system with the MagMAX-96 Total RNA Isolation Kit (Catalog No. AM1830), while the UNC Charlotte testing center used the KingFisher Flex with the MagMAX Viral/Pathogen II (MVP II) Nucleic Acid Isolation Kit (Catalog No. A48383). SARS-CoV-2 infection was confirmed by quantitative PCR following extraction. UNC Charlotte tested samples using the CDC-designed N1, N2, and S targets with the TaqPath COVID-19 Combo Kit (Thermo Fisher Scientific, Catalog No. A47814), whereas StarMed used the N1 target with the same assay platform. Only samples testing positive for SARS-CoV-2 were retained for downstream sequencing.

### Library preparation and sequencing

RNA extracted from SARS-CoV-2-positive clinical samples was reverse transcribed and amplified using a tiled amplicon protocol modified from Pater et al. [99], with the complete laboratory protocol available through protocols.io [100]. Briefly, complementary DNA (cDNA) was generated from extracted RNA, followed by multiplex PCR amplification of the SARS-CoV-2 genome using two ARTIC primer pools. ARTIC primer sets were updated throughout the study as new commercial versions became available, and the most current available version was used whenever possible. When ARTIC primer kits were unavailable, New England Biolabs VarSkip primer sets were substituted. The primer scheme and kit version used for individual samples are recorded in the associated NCBI and GISAID sequence metadata.

PCR products from the two primer pools were combined for each sample, purified using solid-phase reversible immobilization (SPRI) magnetic beads, and quantified by Qubit fluorometry. Sequencing libraries were then prepared by amplicon end repair, sample barcoding, pooling and cleanup, and sequencing-adapter ligation. Libraries were sequenced on Oxford Nanopore Technologies PromethION instruments using R9 FLO-PRO002 flow cells (Oxford Nanopore Technologies, ONT). Runs were initiated using manufacturer-recommended conditions for the SQK-LSK109 ligation sequencing kit, EXP-NBD196 Native Barcoding Expansion kit, and FLO-PRO002 flow cells.

### Sequence assembly and variant calling

Raw Nanopore signal data were initially basecalled in real time using Oxford Nanopore Technologies Guppy software in high-accuracy mode through the MinKNOW interface on the PromethION instrument. Because ONT basecalling algorithms were updated during the study period, all samples were subsequently re-basecalled from the original FAST5 files using the ONT 1.2.1 super-high-accuracy basecalling method to minimize technical variation attributable to changes in basecalling software. SARS-CoV-2 genome assembly and variant calling were then performed using a modified implementation of the ARTIC fieldbioinformatics pipeline (https://github.com/artic-network/fieldbioinformatics). Reads were filtered and size selected using guppyplex, with reads shorter than 250 bp or longer than 700 bp excluded to reduce retention of incomplete or chimeric amplicons. Filtered reads were aligned to the SARS-CoV-2 reference genome using minimap2, followed by polishing, variant calling, and consensus-sequence generation with Medaka (https://github.com/nanoporetech/medaka) using the r941_prom_high_g360 model.

Consensus genomes were assigned to SARS-CoV-2 Pango lineages using Pangolin (https://github.com/cov-lineages/pangolin) versions 3.1.11, 3.1.14, 3.1.16, 3.1.17, 3.1.19, 3.1.20, and 4.1.2. To maintain consistency as lineage definitions were revised during the study, the full dataset was reclassified following each Pangolin update rather than assigning newly generated genomes only with the most recent release. Sequence quality was first evaluated using Pangolin pass/fail criteria based on minimum genome length and the proportion of ambiguous bases. Additional quality control was performed with Nextclade [101], which was used to identify genomes with excessive missing data, ambiguous sites, clustered mutations, premature stop codons, or frameshifts (https://github.com/nextstrain/ncov).

### Geospatial data acquisition and geographic classification

Geospatial visualization of genomic sample distributions across Mecklenburg County, North Carolina was performed at two levels of geographic resolution: ZIP Code Tabulation Areas (ZCTAs) and U.S. Census block groups. Geographic boundary files for both units were obtained from the U.S. Census Bureau’s Topologically Integrated Geographic Encoding and Referencing (TIGER/Line) Shapefile repository [102], which provides authoritative, nationally consistent cartographic boundaries derived from the Master Address File/TIGER System (MAF/TIGER). All boundary geometries were distributed in geographic coordinates (WGS84/NAD83, EPSG:4326) and required no reprojection for web-based rendering. Socioeconomic and demographic attributes including unemployment rates, median household income, poverty rates, population density, housing vacancy, age distributions, household size, and racial/ethnic composition were appended to each geographic unit using tabular data obtained from the City of Charlotte’s Open Data Portal [103]. Genomic samples were assigned to one of six geographic mobility corridors Arc, Wedge, Upper, Campus, I-77, and LYNX based on the ZIP code of each sample’s collection site. Corridor ZIP code compositions were defined in accordance with the Charlotte Strategic Mobility Plan: State of Mobility 2020 [38] (**Supplemental Table 4)**. Corridor boundaries were computed programmatically by dissolving the constituent ZCTA polygons for each group using the Shapely geometry library [104] in Python, ensuring that displayed outlines exactly matched the study’s defined geographic groupings rather than approximated administrative boundaries. Interactive choropleth and dot-density maps were generated as self-contained HTML files using Plotly.js (v2.27.0) [105] with a Mapbox GL tile background (https://github.com/mapbox/mapbox-gl-js), enabling distribution without a web server. Export functionality to PNG, SVG, and PDF formats was implemented using the jsPDF library (v2.5.1) [106]. All geospatial processing was performed in Python 3 using the Shapely (geometry operations), csv, and json standard libraries. An interactive version of the maps is publicly accessible at https://jbolanos93.github.io/Mecklenburg.Maps

### Phylogenetic Analyses

All 2,506 SARS-CoV-2 consensus genomes retained after Pangolin and Nextclade quality control were included in phylogenetic analyses. Sequences are available through GISAID under EpiSet ID **EPI_SET_260601cm**. Genomes were aligned to the Wuhan-Hu-1 reference sequence (NC_045512) using MAFFT v7.525 [107]. Phylogenetic relationships were inferred using CMAPLE, a highly optimized C++ implementation of MAximum Parsimonious Likelihood Estimation designed for likelihood-based phylogenetic inference from large, closely related pathogen genome datasets that substantially reduces computational requirements for pandemic-scale genomic datasets while retaining likelihood-based phylogenetic inference [108].

We used RelTime with Dated Tips (RTDT) [109] in Mega X [110] to time calibrate the MAPLE inferred maximum likelihood topology, with sampling dates for individual viral genomes used as tip calibrations. RTDT is an algebraic method designed for estimating divergence times from temporally sampled molecular sequences, making it particularly well-suited for analyzing pandemic-scale datasets with precise sampling time information. RTDT incorporates a relative rate framework, enabling computational efficiency while maintaining a level of accuracy that is par with more computationally complex Bayesian approaches to divergence time estimation such as those implemented in BEAST [111–113], including for the analysis of SARS-CoV-2 data [114].

### Reconstructing the history of transmission

We reconstructed the geographic history of SARS-CoV-2 lineages using the discrete phylogeographic diffusion model implemented in BEAST X v10.5.0 [43,115] with likelihood calculations accelerated using BEAGLE v4.0.0 [116]. This model integrates ancestral state reconstruction (ASR), a well-established method in evolutionary inference [50,117–119], with a diffusion model that models viral spread through distinct transmission events between predefined geographic units [120]. This approach allowed us to quantify the directionality and frequency of transitions between on Mecklenburg defined groups while integrating branch-specific rate variation to accommodate heterogeneity in transmission dynamics [120]. Samples were assigned to six states representing major socioeconomic and infrastructural components of the Charlotte metropolitan landscape: Arc, Wedge, Upper, Campus, I-77 highway corridor, and LYNX light-rail corridor (**Figure 1**). The Arc, Wedge, and Upper regions followed spatial delimitations established by Charlotte’s Future 2040 Comprehensive Plan, whereas Campus, I-77, and LYNX were defined separately to evaluate the roles of the university and major transportation corridors in metropolitan lineage movement. The time-calibrated phylogeny estimated above was held fixed during these analyses, allowing uncertainty in geographic-state histories and transition parameters to be estimated conditional on the inferred topology and divergence times.

Four independent Markov chain Monte Carlo analyses were run for up to 250,000,000 generations to estimate transmission histories. Runs were stopped at 245,900,000 generations as inspection of the likelihood and other parameter values in Tracer v1.7.2 [121] indicated convergence between runs, with all effective sample size (ESS) values indicating effective sampling of the target distributions of all parameters (ESS >200). To verify that posterior estimates were informed by the empirical data, an additional analysis sampling exclusively from the prior was conducted. Posterior trees were summarized using functions implemented in Babel (https://github.com/rbouckaert/Babel) including the LineagesThroughTimeCounter function to quantify the distribution of lineages through time and the transitionStateCounter function to quantify reconstructed transitions among geographic states. Transition histories were subsequently summarized and visualized in R using functions from circlize v0.4.16 [122,123], treedataverse v0.0.1 [124,125], and tidyverse v0.4.6 [126], as well as spread-gl v1.0.0 for web based spatial visualization [127]. Temporal patterns in reconstructed lineage movement were compared with publicly reported SARS-CoV-2 incidence in Mecklenburg County obtained from the North Carolina Respiratory Virus Summary Dashboard (https://covid19.ncdhhs.gov/dashboard).

To evaluate the robustness of inferred lineage-movement patterns to reduced sampling depth, we repeated the analysis across 200 randomly subsampled datasets, each containing 700 genomes drawn without replacement from the complete dataset **(Supplemental Figure 1)**. For each replicate, we quantified reconstructed transitions within and among the six geographic states and compared their distributions with estimates from the complete dataset. We specifically evaluated whether the rank order and relative magnitude of directional transitions were retained across subsampled datasets, providing a sensitivity analysis of the inferred source–sink structure to variation in genomic sampling intensity.

### Quantification of regional export propensity and export odds

To quantify the relative tendency of each geographic state to contribute to outward viral lineage dispersal, we calculated export propensity across posterior ancestral-state reconstructions. For each posterior tree, branches were classified according to the reconstructed geographic states of their parent and child nodes. A branch was classified as within-region (*W*) when parent and child states were identical and as an export (*E*) when the child-state differed from that of the parent. Export propensity for region *r* in posterior sample *t* was calculated as

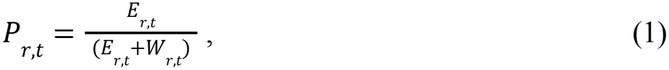

representing the proportion of reconstructed lineage relationships originating within a region that transitioned to a different geographic state. Following removal of burn-in, posterior trees from four independent MCMC chains were combined using LogCombiner, and 3,000 posterior samples were retained for analysis. Export propensity distributions were summarized by posterior medians and 95% highest posterior density intervals, thereby describing reconstructed lineage dispersal estimates incorporating uncertainty in the phylogeographic model.

To compare export propensity between regions while preserving the paired structure of each posterior reconstruction, we calculated pairwise export odds ratios separately within every posterior sample. For regions *A* and *B*, the export odds ratio was calculated as

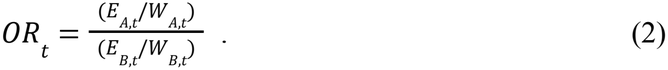

An odds ratio greater than 1 indicates greater relative export propensity for region *A*, whereas a value below 1 indicates greater export propensity for region *B*. Because both regions were compared within the same posterior reconstruction, these calculations preserve their joint uncertainty rather than comparing independently summarized marginal distributions. For each regional pair, we calculated the posterior probability of greater export propensity in region *A* as the proportion of posterior samples for which *OR_t_* (*A*, *B*) > 1. Pairwise odds-ratio distributions were summarized using posterior medians and 95% HPD intervals calculated on the log scale and subsequently exponentiated (**Supplemental Table 3**).

## Acknowledgements

Dr. Robert Jones at the UNC Charlotte Student Health Center and Dr. Angelica Martins in the UNC Charlotte Division of Research provided samples and COVID-19 diagnostic test metadata. Specimens collected off-campus and sequenced by UNC Charlotte were provided by StarMed Health Care, along with relevant metadata. Metadata was managed and aggregated as permitted under UNC Charlotte protocol IRB 21-0113.

## Funding

This research was supported by COVID-19 contract funding from The NC Collaboratory CORVASEQ project (CG and JS), Mecklenburg County Public Health (CG, JS, WT, AH, JF), and the State of North Carolina (CG, JS and AD) and by National Science Foundation of the United States of America RAPID 2031204 (AD). JB was supported by a graduate teaching assistantship from the UNC Charlotte Department of Bioinformatics and Genomics.

## Conflict of Interest

The authors declare no conflict of interest.

## Declaration of generative AI and AI-assisted technologies in the writing process

During the preparation of this work the authors used the Anthropic Claude LLM assistant (v. Opus 5.5) in order to obtain feedback and improve the initial draft. Claude was also used to debug code. The Claude instance was governed by an individual subscription contract (J. Bolanos) and subscriber work was not shared with Anthropic for the purposes of improving the model. After using this service, the authors reviewed and manually line- and copy-edited the entire manuscript following a traditional, human-centered workflow for iterative revision of academic manuscripts. Code with version history is available for review via GitHub. We take full responsibility for the content of the submitted manuscript and its supporting code.

## CRediT author roles

Bolanos: Conceptualization, Methodology, Investigation, Formal Analysis, Visualization, Software, Writing – Original Draft, Writing – Review and Edit

Dornburg: Conceptualization, Methodology, Visualization, Writing – Original Draft, Writing – Review and Edit

Roseberry: Funding Acquisition, Project Administration, Supervision, Writing – Review and Edit

Gibas: Conceptualization, Funding Acquisition, Project Administration, Supervision, Visualization, Writing – Original Draft, Writing – Review and Edit

## Data Availability

SARS-CoV-2 sequence has been deposited to GISAID (doi: doi.org/10.55876/gis8.260601cm). All code used for analyses has been archived on Zenodo (DOI:10.5281/zenodo.23630793; URL: https://doi.org/10.5281/zenodo.23630793). Data has been made available in GISAID and Zenodo with geographic aggregation at levels specified by UNC Charlotte protocol IRBIS 21-0113. The authors welcome inquiries regarding data sharing agreements for disaggregated data.

## Notes

### Competing Interest Statement

The authors have declared no competing interest.

